# Structural basis of a two-enzyme handoff during completion of target-primed reverse transcription

**DOI:** 10.64898/2026.12.11.773296

**Authors:** Hemant N Goswami, Daniel W Shneider, Akanksha Thawani

## Abstract

Genome insertion by non-LTR retrotransposons requires conversion of an RNA-templated first-strand intermediate into a completed double-stranded DNA insertion while preserving the partially integrated product, but how this transition is achieved has remained unresolved. Here, using the R2 retrotransposon, we capture the structural pathway that completes TPRT and reveal an asymmetric two-enzyme handoff. Cryo-EM structures show that the initiating R2 enzyme remains anchored to the first-strand cDNA, while remodeling of the bound 3′ UTR RNA exposes a surface that recruits a second R2 enzyme to the opposite side of the target DNA. The recruited enzyme first provides the nuclease active site for opposite-strand cleavage, with inter-enzyme geometry specifying the cleavage position. Following cleavage, the recruited enzyme undergoes a large-scale reorganization that repositions its reverse-transcriptase domain for complementary-strand synthesis. Biochemical reconstitution further shows that R2 retrotransposon itself provides the polymerase activity and that processing of the post-cleavage intermediate licenses entry into the synthesis state. Together, these findings resolve a long-standing problem in retrotransposon biology by defining the structural mechanism of TPRT completion. They further reveal how a compact molecular machine expands its catalytic repertoire by repurposing a second copy of the same multifunctional enzyme across distinct nuclease and polymerase states.

## Introduction

Non-LTR retrotransposons are widespread mobile genetic elements that propagate through target-primed reverse transcription (TPRT), in which an element-encoded protein cleaves genomic DNA and uses the exposed 3′ hydroxyl to prime reverse transcription of its RNA template^1–6^. This compact mode of RNA-templated genome insertion has also inspired the development of genome-writing systems^7–11^. TPRT, however, creates a unique completion problem: once reverse transcription has begun, the nascent cDNA is covalently linked to its genomic target, and the retrotransposon must preserve this partially integrated product while carrying out the remaining reactions required to generate a double-stranded insertion. Although recent studies have defined examples of how TPRT is initiated, how this first-strand intermediate is converted into a completed insertion remains a long-standing unresolved problem across non-LTR retrotransposons.

R2 retrotransposons provide a powerful system for dissecting this problem. R2 inserts site-specifically into 28S ribosomal DNA using a single multifunctional protein that combines DNA-binding, restriction-like endonuclease (RLE), and reverse-transcriptase activities^1,12–17^. Its compact architecture has also enabled efficient and targeted long-cargo insertion in mammalian^8–11,18,19^ and plant^20,21^ genomes through RNA-templated delivery. Structural and biochemical studies have revealed how R2 recognizes its target, cleaves the first DNA strand, and initiates reverse transcription^10,22–24^. TPRT completion, however, requires two additional reactions whose mechanism remains unclear: cleavage of the opposite DNA strand at a defined position and synthesis of the complementary DNA strand.

How these reactions are organized and coupled has been the subject of competing models. R2 retrotransposon must cleave the opposite DNA strand with reverse polarity precisely two nucleotides upstream of the first-strand nick^10,15,24–27^ and subsequently synthesize the complementary DNA strand to generate a double-stranded product. Proposed mechanisms invoke repositioning or template jumping by the initiating R2 enzyme^10,18,23^, completion by host factors^27–29^ or recruitment of additional R2 enzymes^13^. Biochemical and cellular studies^10,13,15,24,26^, including recent work^27^, support aspects of these possibilities but the available data remain compatible with alternative and mutually exclusive models, and do not establish how the pathway proceeds. In particular, the architecture of the completion intermediates, the identity of the polymerase responsible for complementary-strand synthesis, and the mechanistic evidence needed to distinguish among these models of TPRT completion remains to be determined (Fig. 1a).

**Fig. 1.**
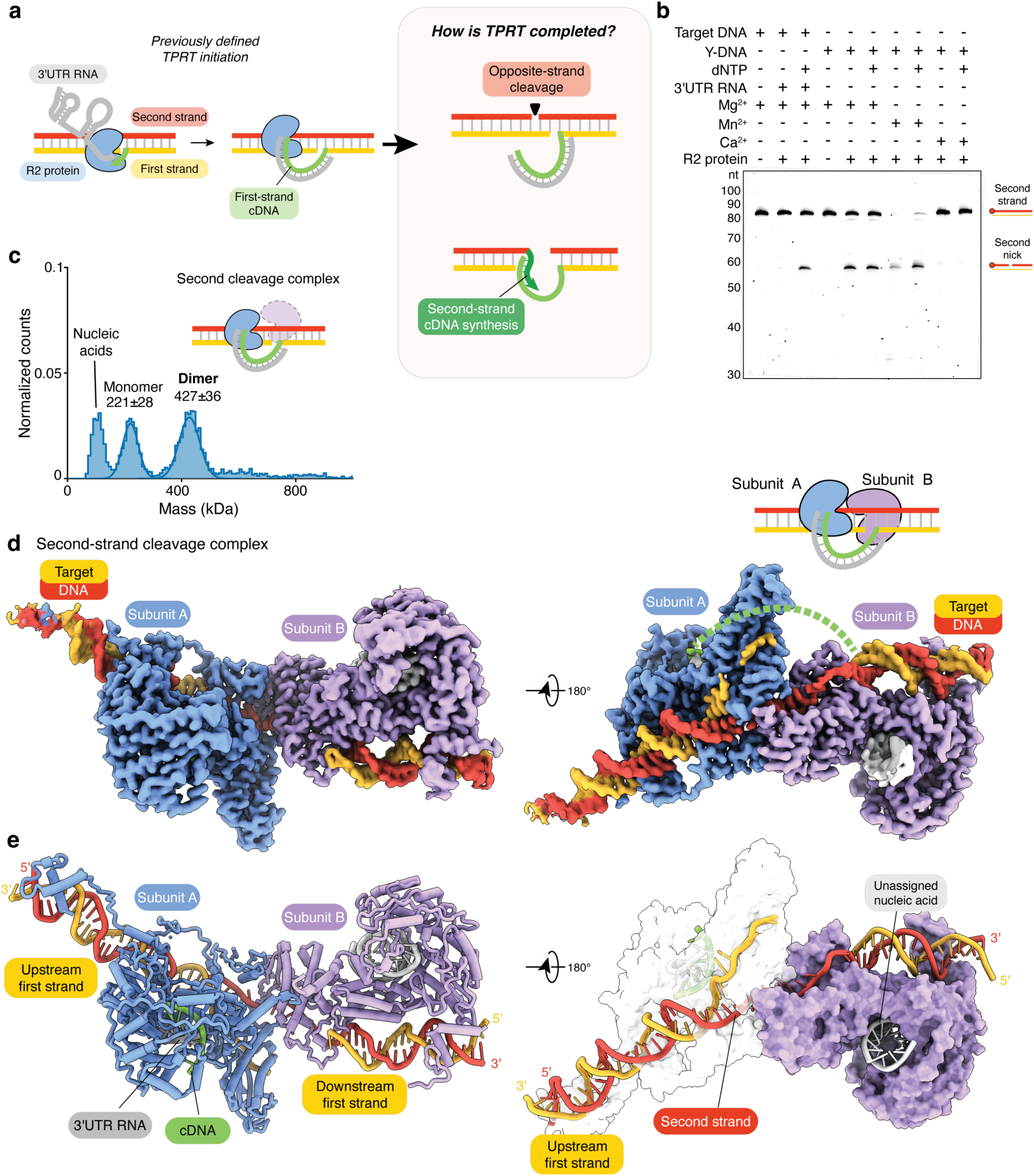
R2 forms an asymmetric two-enzyme complex for opposite-strand cleavage. **(a)** Schematic of R2 TPRT. Previously characterized initiation complexes define first-strand cleavage and reverse transcription, but how TPRT is completed to generate a double-stranded DNA insertion remains unresolved. Completion requires cleavage of the opposite DNA strand followed by complementary-strand cDNA synthesis. **(b)** Denaturing urea-PAGE analysis of R2 activity on duplex target DNA or a pre-formed Y-DNA scaffold that mimics the first-strand TPRT intermediate. On duplex target DNA, opposite-strand cleavage requires dNTP-dependent first-strand cDNA synthesis, whereas Y-DNA supports opposite-strand cleavage directly, indicating that the scaffold bypasses initiation while preserving the nucleic-acid architecture required for progression beyond first-strand synthesis. Mg²⁺ supports site-specific opposite-strand cleavage, Mn²⁺ broadens the cleavage pattern, and Ca²⁺ arrests the complex before cleavage. *Gf_short_* RNA in included where indicated. **(c)** Mass photometry analysis of R2 assemblies. R2 assembled on Y-DNA under conditions that precede opposite-strand cleavage enriches a higher-mass species consistent with two R2 molecules bound to the nucleic-acid substrate. Values indicate fitted molecular masses for the major species. **(d)** Cryo-EM reconstruction of the R2 complex before opposite-strand cleavage, resolved to 3.3 Å overall resolution. The structure reveals an asymmetric two-enzyme assembly organized around a single first-strand TPRT intermediate. Subunit A remains engaged with the upstream target DNA, first-strand cDNA, and 3′ UTR RNA, whereas subunit B is recruited to the downstream target DNA. **(e)** Atomic model of the two-enzyme cleavage complex. The initiating enzyme, subunit A, remains bound to the first-strand TPRT product, while the recruited enzyme, subunit B, engages the remodeled downstream target DNA and positions the intact opposite strand near its RLE active site. Target DNA strands are colored yellow and red, cDNA green, 3′ UTR RNA gray, subunit A blue, subunit B lavender, and unassigned nucleic-acid density silver.

Here, we define the structural pathway for completion of TPRT and reveal an unexpected asymmetric two-enzyme handoff. Cryo-EM structures of opposite-strand cleavage and complementary-strand synthesis states show that the initiating R2 enzyme remains anchored to the first-strand intermediate while a second R2 molecule is recruited to the opposite side of the target DNA. The resulting two-enzyme architecture positions the nuclease active site of the recruited enzyme for precisely offset opposite-strand cleavage. Rather than dissociating after cleavage, the recruited enzyme is retained and undergoes a large-scale reorganization that repositions its reverse-transcriptase domain for complementary-strand synthesis. Remodeling of the 3′ UTR RNA and processing of the DNA intermediate license progression between these structurally and catalytically distinct states. Thus, our work resolves the long-standing problem of TPRT completion not by repeatedly repositioning a single enzyme or relying exclusively on host catalytic activities, but by maintaining the initiating enzyme on the nascent insertion while dynamically repurposing a second copy of the same multifunctional protein from nuclease to polymerase.

## Results

### First-strand synthesis triggers a two-enzyme R2 assembly for second-strand nicking

How R2 cleaves the opposite DNA strand following first-strand reverse transcription, the first step toward completion of TPRT, has remained unclear. To capture the state immediately preceding this transition, we assembled a nucleic-acid scaffold in which the first DNA strand was nicked and extended with cDNA complementary to the minimal R2 3′ UTR RNA^8,24^, hereafter, Y-DNA (Fig. 1a). This scaffold supported efficient second-strand nicking by the avian R2 protein from zebra finch *Taeniopygia guttata* (R2Tg; hereafter R2), which has recently been adapted for RNA-templated transgene insertion in human cells and plants^8,9,11,20,21^. The cleavage product matched that generated during complete TPRT reactions (Fig. 1b)^10,24,25^, demonstrating that the scaffold bypassed initiation while preserving the substrate architecture required for second-strand cleavage. Unexpectedly, mass photometry revealed enrichment of a larger species consistent with two R2 enzymes bound to nucleic acid, a result further supported by size-exclusion chromatography (Fig. 1c and Extended Data Fig. 1). Thus, progression beyond first-strand synthesis is accompanied by recruitment of a second R2 enzyme before opposite-strand cleavage.

To visualize this state directly, we arrested the reaction and determined its structure by cryo-EM (Fig. 1b and Methods). To our surprise, the resulting 3.3 Å reconstruction of the second-strand cleavage complex revealed a well-ordered asymmetric two-enzyme complex assembled around a single target-DNA intermediate (Fig. 1d,e, Extended Data Figs. 2-5a, Supplementary Movies 1-2). The initiating enzyme, subunit A, remains bound to the upstream rDNA and first-strand cDNA, whereas the recruited enzyme, subunit B, engages the downstream target DNA and forms an extensive interface with subunit A. The two R2 enzymes therefore occupy distinct positions and engage different regions of the same insertion intermediate (Fig. 1d,e and Fig. 2a).

**Fig. 2.**
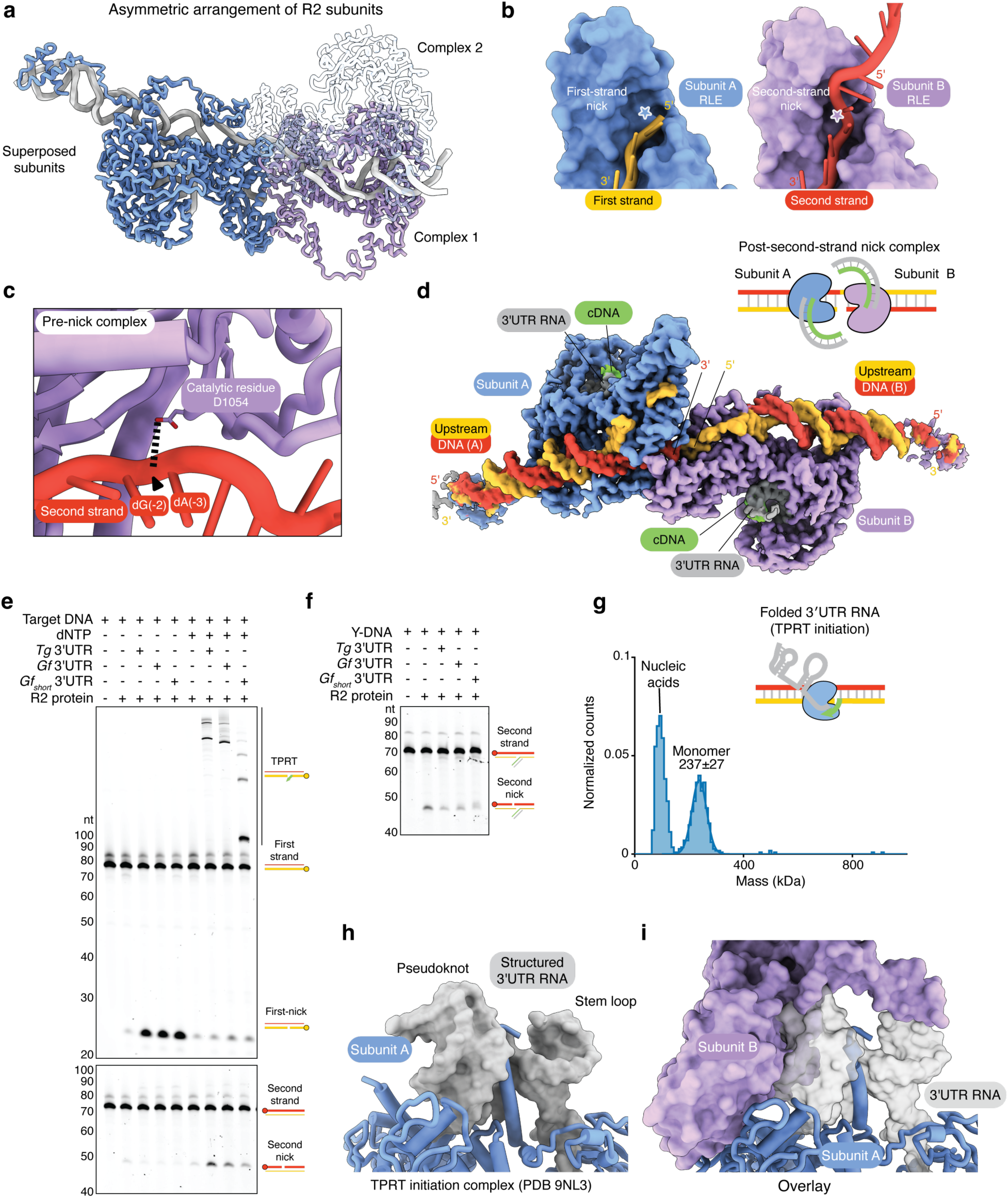
The recruited R2 enzyme executes opposite-strand cleavage, while 3′ UTR remodeling gates assembly of the two-enzyme complex. **(a)** Structural comparison of subunits A and B in the two-enzyme cleavage complex. Superposition of subunit B onto subunit A highlights the asymmetric organization of the complex and the nonequivalent positions adopted by the initiating and recruited enzymes. **(b)** Comparison of the RLE active sites of subunits A and B. Subunit A remains positioned at the first-strand cleavage site, whereas subunit B engages the opposite DNA strand with analogous strand polarity, placing the recruited RLE active site at the physiological opposite-strand cleavage site. **(c)** Close-up of the subunit B RLE active site before cleavage. Catalytic residue D1054 is positioned adjacent to the expected cleavage site between dG(−2) and dA(−3), while the scissile phosphate remains intact in the trapped complex. **(d)** Cryo-EM reconstruction of the post-cleavage two-enzyme complex, resolved to 3.7 Å overall resolution. Following opposite-strand cleavage, the asymmetric architecture persists, while the nucleic-acid substrate is remodeled: the downstream DNA becomes flexible or disordered and the cleaved upstream target-DNA segments remain juxtaposed within the complex. Target DNA strands are colored yellow and red, cDNA green, 3′ UTR RNA gray, subunit A blue, and subunit B lavender. **(e)** Denaturing urea-PAGE analysis of R2 activity on duplex target DNA in the presence of different 3′ UTR RNAs: full-length *T. guttata* 3′ UTR RNA, full-length *G. fortis* 3′ UTR RNA, or minimal *Gf_short_* RNA, each containing 5-nt homology to the primer strand. In the absence of dNTPs, 3′ UTR RNA supports first-strand cleavage while suppressing opposite-strand cleavage. Addition of dNTPs permits first-strand cDNA synthesis and activates opposite-strand cleavage. **(f)** Denaturing urea-PAGE analysis of R2 activity on pre-formed Y-DNA in the presence of excess folded 3′ UTR RNA. Folded 3′ UTR RNA suppresses opposite-strand cleavage even when first-strand synthesis is bypassed, indicating that the structured RNA directly opposes formation or activity of the two-enzyme cleavage complex. **(g)** Mass photometry analysis of R2 initiation complexes assembled on first-strand pre-cleaved duplex target DNA with 3′ UTR RNA and ddTTP. These initiation complexes remain predominantly monomeric, in contrast to the two-enzyme complexes assembled on Y-DNA after first-strand synthesis. **(h)** Structured 3′ UTR RNA in the monomeric R2 TPRT initiation complex. The RNA pseudoknot occupies a surface on subunit A that subsequently forms the recruitment interface for subunit B. **(i)** Superposition of the TPRT initiation complex onto subunit A of the two-enzyme cleavage complex. The folded 3′ UTR RNA sterically overlaps with the subunit B binding site, supporting a model in which the 3′ UTR RNA prevents premature recruitment of the second R2 enzyme during initiation. First-strand synthesis remodels the RNA and exposes this interface, thereby licensing assembly of the two-enzyme complex.

This architecture immediately resolves how R2 retrotransposon gains access to the opposite DNA strand without releasing the first-strand cDNA product it generated. TPRT initiating enzyme remains anchored to the first cDNA, while recruited enzyme is positioned on the opposite side of the target site to engage the intact second strand. Thus, progression from first-strand synthesis to opposite-strand cleavage is achieved by recruitment of a second R2 enzyme rather than repositioning of the initiating complex.

### The recruited R2 enzyme supplies the active site for opposite-strand cleavage

The asymmetric assembly immediately explains how R2 retrotransposon cleaves a DNA strand of opposite polarity. In previously defined initiation complexes, the endonuclease active site of the initiating enzyme is oriented toward the first-strand cleavage site and is geometrically incompatible with access to the opposite strand^10,22–24^. In the two-enzyme cleavage complex, this constraint is overcome by placing a second endonuclease active site with an inverted polarity on the opposite side of the insertion intermediate (Fig. 2b-c).

The intact second DNA strand traverses the complex and enters the RLE active site of subunit B (Fig. 2b-c). Subunit A remains in an initiation-like configuration on the upstream rDNA and first-strand cDNA (Extended Data Fig. 5b), whereas subunit B binds the downstream target DNA in the opposite orientation. The catalytic residue D1054 of the PD(D/E)xK nuclease motif engages the second strand between dG(−2) and dA(−3) nucleobases, positioning the active site at the physiological second-strand cleavage site precisely two nucleotides upstream of the first-strand nick (Fig. 2c). The two R2 enzymes therefore engage opposite strands of the same insertion intermediate with the polarity required for catalysis.

Importantly, the two-enzyme complex persists after cleavage. A post-cleavage structure retains the asymmetric organization of subunits A and B and keeps the cleaved upstream DNA segments in close apposition within a remodeled assembly (Fig. 2d, Extended Data Fig. 2d-e, Extended Data Figs. 6-8). Thus, recruitment of the second R2 enzyme does more than provide an additional nuclease: it solves the geometric problem of opposite-strand cleavage while maintaining the partially inserted product in an organized complex for subsequent steps of insertion.

### 3′ UTR remodeling gates recruitment of the second R2 enzyme

Recruitment of a second R2 enzyme raises an important timing problem: the two-enzyme complex must form only after first-strand synthesis, not during TPRT initiation. The 3′ UTR RNA provides this control. In complete TPRT reactions, folded 3′ UTR RNA supported first-strand nicking but suppressed opposite-strand cleavage in the absence of dNTPs; addition of dNTPs restored second-strand cleavage together with cDNA synthesis (Fig. 2e). Excess folded 3′ UTR RNA likewise inhibited cleavage on the second-strand cleavage substrate (Fig. 2f), indicating that the structured RNA itself opposes formation or activity of the two-enzyme state.

Consistent with this gating model, the oligomeric state of R2 changes accordingly. Mass photometry showed that complexes stalled during TPRT initiation remain predominantly monomeric, whereas second cleavage complexes form the two-enzyme assembly (Fig. 2g, compare Fig. 1c; Extended Data Fig. 9a). Structural comparison explains this transition. Superposition of the initiation complex^24^ onto subunit A of the two-enzyme cleavage complex shows that the structured 3′ UTR RNA occupies the same surface used to recruit subunit B (Fig. 2h,i). During initiation, the RNA therefore masks the second-enzyme binding surface. First-strand synthesis remodels the 3′ UTR RNA and exposes this interface, enabling assembly of the asymmetric two-enzyme complex.

Thus, the R2 RNA template has a second function beyond serving as the substrate for reverse transcription: its remodeling creates the signal that licenses assembly of the second catalytic enzyme that performs opposite-strand cleavage. The 3′ UTR RNA therefore acts as a molecular gate that enforces the order of the first two stages of TPRT completion.

### Inter-enzyme geometry defines the second-strand cleavage site

The second-strand cleavage complex suggests that nick position is encoded by the geometry of the two-enzyme assembly. Recruitment of subunit B bends the downstream target DNA by ∼40°, exposing the opposite strand and directing it across the recruited enzyme toward its RLE active site (Fig. 3a, Extended Data Fig. 9b-d). Despite acting on the opposite DNA strand, subunit B engages its substrate in a geometry closely related to that used by the initiating R2 enzyme during first-strand cleavage (Fig. 3b-c, Extended Data Fig. 9e). The two enzymes therefore deploy a similar DNA-recognition mode on opposite sides of the insertion intermediate, placing their nuclease active sites at a defined spatial offset of two nucleotides across the two DNA strands.

**Fig. 3.**
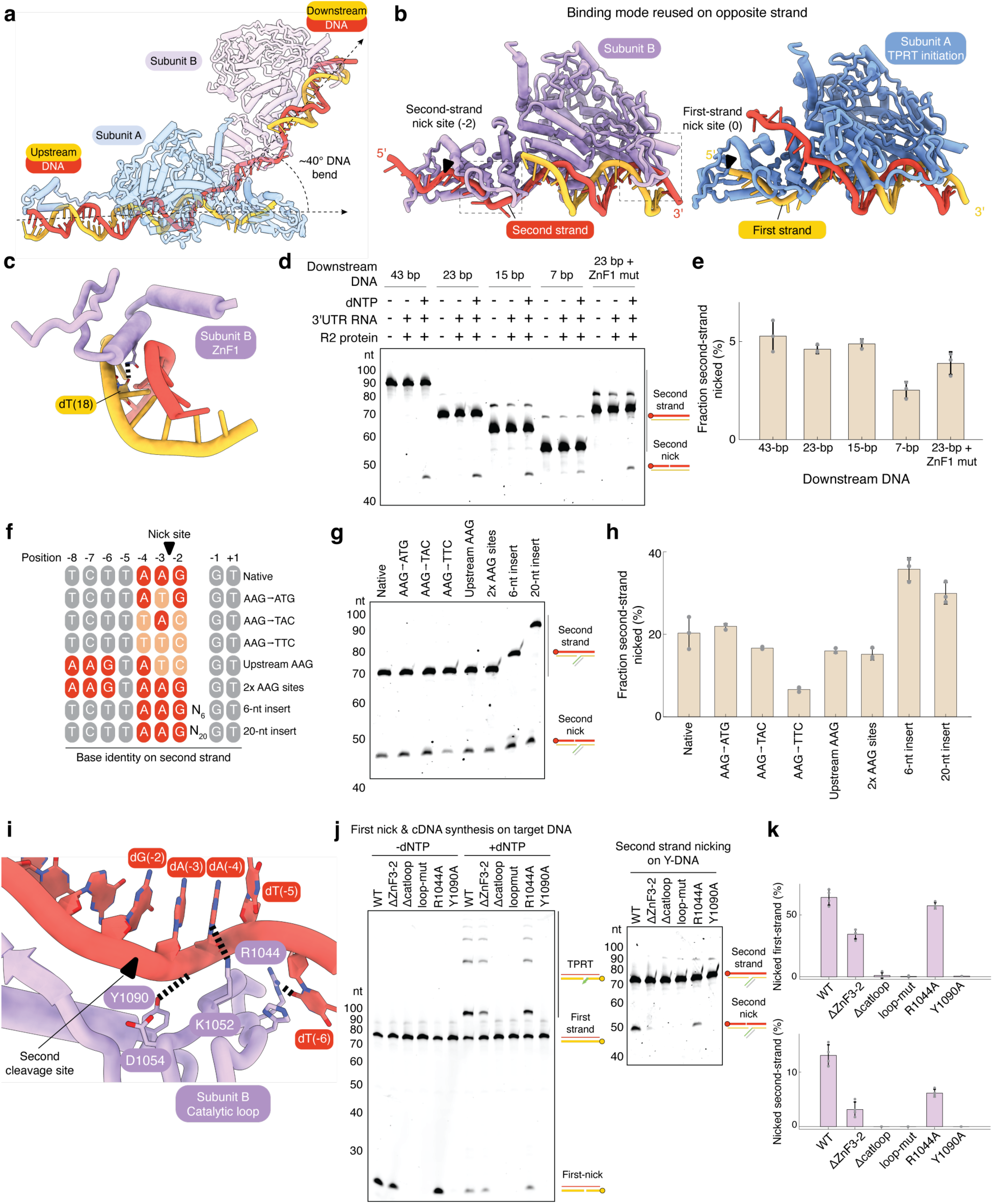
Inter-enzyme geometry specifies the position of opposite-strand cleavage. **(a)** Structure of the two-enzyme cleavage complex showing remodeling of the downstream target DNA upon subunit B recruitment. The downstream DNA bends by approximately 40°, exposing the opposite strand and directing it toward the RLE active site of subunit B. **(b)** Comparison of subunit B in the two-enzyme cleavage complex with R2 in the monomeric TPRT initiation complex. The recruited enzyme reuses an initiation-like DNA-binding geometry on the opposite strand, positioning its RLE active site at a defined distance from the first-strand cleavage site. **(c)** Close-up of the subunit B ZnF1 interaction with downstream duplex DNA. A base-specific contact with dT(18) is indicated by a dashed line. **(d)** Denaturing urea-PAGE analysis of opposite-strand cleavage on Y-DNA substrates with altered downstream duplex length or substitutions in the ZnF1-associated DNA sequence. **(e)** Quantification of opposite-strand cleavage from the assays in (d). Bars show mean ± s.d. from three biological replicates; individual replicate values are shown as points. **(f)** Y-DNA substrates used to test whether local DNA sequence or spacing specifies the opposite-strand cleavage site. The native AAG motif adjacent to the cleavage site was substituted with ATG, TAC, or TTC, repositioned upstream, duplicated to create two AAG motifs, or combined with 6-nt or 20-nt insertions in the exposed opposite-strand region. **(g)** Denaturing urea-PAGE analysis of opposite-strand cleavage on the substrates shown in (f). Substitution of the native AAG motif reduces cleavage efficiency, whereas repositioning or duplicating the motif, or increasing the length of the exposed strand, does not redirect cleavage from the native site. **(h)** Quantification of opposite-strand cleavage from the assays in (g). Bars show mean ± s.d. from three biological replicates; individual replicate values are shown as points. **(i)** Close-up of the subunit B catalytic-loop region at the opposite-strand cleavage site. Residues surrounding the RLE active site, including R1044, K1052, D1054, and Y1090, contact the DNA adjacent to the scissile phosphate. Dashed lines indicate polar contacts. **(j)** Denaturing urea-PAGE analysis of wild-type and mutant R2 proteins. First-strand cleavage and cDNA synthesis were assayed on duplex target DNA with *Gf_short_* RNA, whereas opposite-strand cleavage was assayed directly on Y-DNA to distinguish effects on the recruited-enzyme cleavage step. **(k)** Quantification of first-strand and opposite-strand cleavage from the assays in (j). Bars show mean values from four biological replicates; individual replicate values are shown as points.

We tested whether this offset is imposed by the DNA sequence itself. Second-strand cleavage tolerated substantial changes in downstream duplex length and sequence, although activity declined when the available duplex became too short (Fig. 3d,e). Sequence changes around the native AAG motif also altered cleavage efficiency (Fig. 3f-h). However, moving or duplicating this motif, or changing the extent of exposed single-stranded DNA, did not redirect cleavage to a new position. Local DNA features therefore influence how efficiently R2 cleaves but do not encode the position of the cleavage site.

The structure instead identifies a network of protein contacts that fixes the cleavage geometry. The N-terminal zinc-finger region of subunit A contacts the recruited subunit, while residues surrounding the subunit B catalytic loop engage the second strand near the scissile phosphate (Fig. 3i,j; Extended Data Figs. 10-11). Perturbing the inter-subunit interface preferentially reduced second-strand cleavage, and R1044A produced a separation-of-function phenotype in which first-strand nicking and cDNA synthesis were largely preserved but second-strand cleavage was strongly impaired (Fig. 3j,k; Extended Data Fig. 11).

Together, these data indicate that the second-strand cleavage position is defined primarily by the relative geometry of the two R2 enzymes. Inter-subunit contacts set the distance between the first-strand nick and the recruited RLE active site, while DNA bending and local contacts promote cleavage at that position. Thus, the two-enzyme architecture converts the position of the first-strand nick into a second cleavage event precisely two nucleotides upstream.

### R2 catalyzes complementary-strand synthesis

The identity of the polymerase responsible for complementary-strand synthesis during completion of non-LTR retrotransposon insertion has remained unresolved. Models have proposed that the initiating retrotransposon enzyme re-engages the DNA or that host DNA polymerases complete the insertion^10,27–29^. Because subunit B remains bound after opposite-strand cleavage, we asked whether the recruited R2 enzyme itself might carry out the second polymerization reaction.

Efficient R2 insertion in human cells depends on homology between the newly synthesized first-strand cDNA and upstream target rDNA^8,10,20^, suggesting that annealing of these sequences could generate a primer for complementary-strand synthesis. Yet substrates containing upstream homology supported efficient second-strand cleavage but little detectable complementary-strand synthesis, even when the paired 3′ UTR RNA was removed to mimic RNA displacement (Fig. 4a). Thus, formation of the second nick and availability of homologous sequence are not sufficient to engage the R2 polymerase activity.

**Fig. 4.**
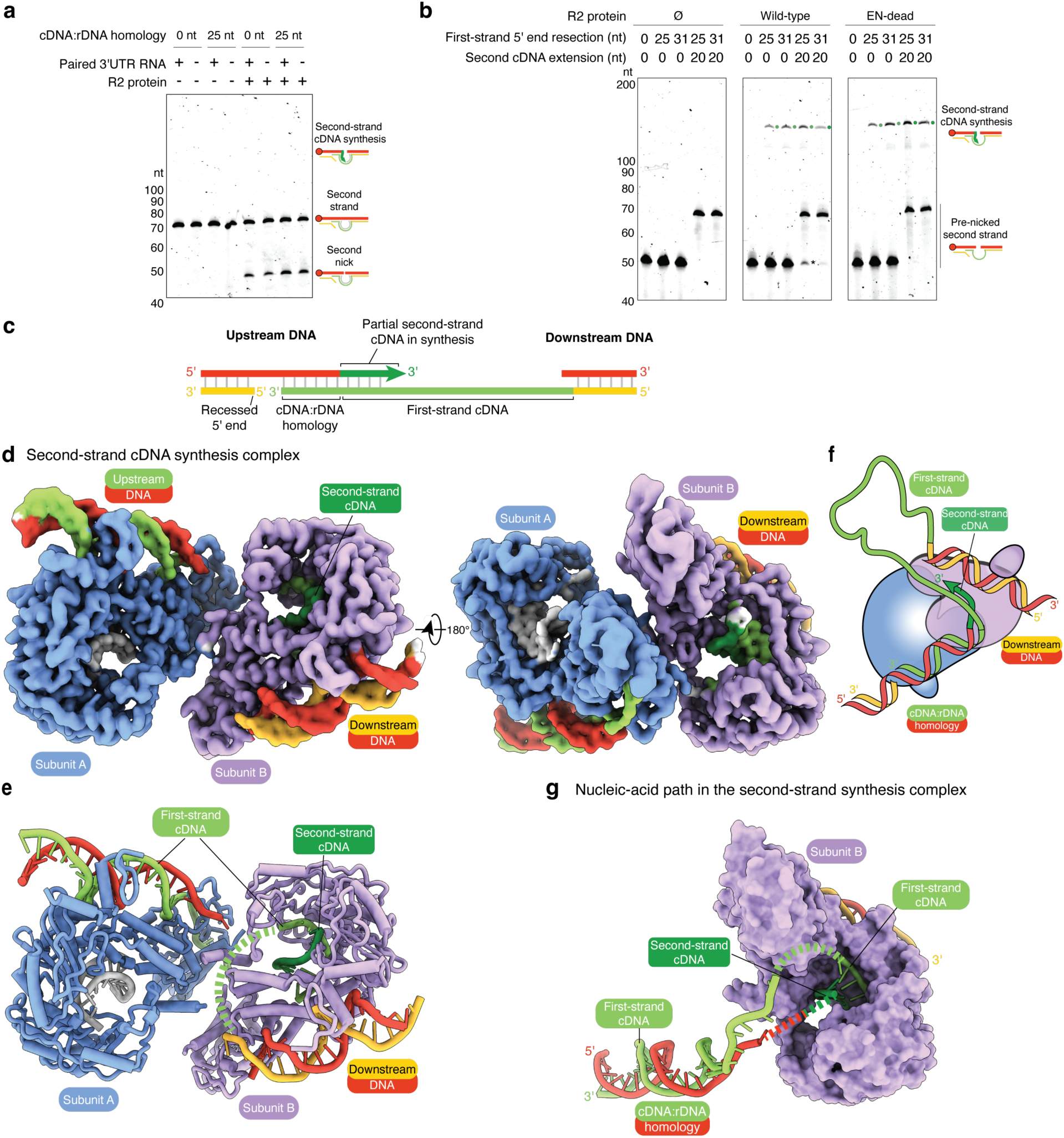
R2 catalyzes second-strand cDNA synthesis and forms a remodeled two-enzyme synthesis complex. **(a)** Denaturing urea-PAGE analysis testing whether upstream cDNA homology is sufficient to support second-strand cDNA synthesis from an intact late-stage TPRT substrate. R2 efficiently catalyzes opposite-strand cleavage, but second-strand cDNA synthesis is not detected when the target DNA remains otherwise intact, even in the presence of upstream homology. **(b)** Denaturing urea-PAGE analysis of second-strand cDNA synthesis on defined post-cleavage substrate mimics. Pre-nicking the second strand alone remains insufficient to support robust synthesis, whereas introduction of a recessed first-strand 5′ end strongly stimulates second-strand cDNA synthesis. Extension of the expected second-strand cDNA product preserves activity and was used to stabilize the synthesis state for structural analysis. **(c)** Schematic of the substrate used to capture the second-strand synthesis complex. The substrate contains upstream cDNA homology, a recessed first-strand 5′ end, and a pre-extended second-strand cDNA product. **(d-e)** Cryo-EM reconstruction and atomic model of the R2 second-strand synthesis complex shown in two orientations. The remodeled two-enzyme assembly engages a reorganized nucleic-acid intermediate containing an upstream cDNA homology region and a downstream target-DNA segment. Subunit A remains associated with the upstream region, whereas subunit B engages the downstream substrate in a synthesis-competent state. Target DNA strands are colored yellow and red, first-strand cDNA light green, second-strand cDNA dark green, unassigned density silver, subunit A blue, and subunit B lavender. **(f)** Cartoon model of the nucleic-acid organization in the second-strand synthesis complex. The upstream cDNA homology region and downstream target DNA follow distinct trajectories and are linked by the intervening first-strand cDNA, suggesting that this flexible connection enables assembly of the remodeled synthesis state. **(g)** Isolated view of the nucleic-acid path through subunit B. The first-strand cDNA and extending second-strand cDNA are positioned within the reverse-transcriptase core of the recruited subunit, consistent with a synthesis-competent configuration.

Productive insertion in cells is accompanied by exonucleolytic processing of the 5′ end of the first DNA strand^29^, raising the possibility that this creates the substrate required for complementary-strand synthesis. Introducing a 25-nt 5′ resection into an otherwise intact target substrate produced a striking change in our reaction outcome: R2 enzyme now catalyzed second-strand cleavage followed by complementary-strand cDNA synthesis in the same reaction (Extended Data Fig. 12). This establishes that R2 enzyme can execute both reactions required after first-strand synthesis and identifies first-strand DNA processing as the transition that permits entry into the final step of TPRT.

Defined post-cleavage intermediates revealed where this processing acts. A pre-formed second-strand cleaved site remained poorly competent for synthesis with either wild-type or endonuclease-deficient R2 (Fig. 4b). In contrast, 25- or 31-nt resection of the first DNA strand supported robust complementary-strand synthesis (Fig. 4b, Extended Data Fig. 12). First-strand processing therefore acts directly at the synthesis step, converting the post-cleavage intermediate into a substrate accessible to the R2 reverse transcriptase. Resection likely exposes the nascent first-strand cDNA for annealing to upstream target homology, generating a primer-template junction and reorganizing the insertion intermediate into a synthesis-competent configuration. A 20-nt extension of the expected complementary-strand cDNA product preserved efficient synthesis while stabilizing this state for structural analysis (Fig. 4b).

Together, these results establish that R2 retrotransposon itself supplies the polymerase activity for complementary-strand synthesis. First-strand DNA processing licenses access to this activity, allowing the R2 enzymes that catalyzes opposite-strand cleavage to proceed into the second polymerization step of TPRT.

### A remodeled two-enzyme complex captures complementary-strand synthesis

How the R2 insertion complex is reorganized to synthesize the complementary DNA strand has been unknown. We therefore captured R2 retrotransposon on a substrate that supports complementary-strand synthesis and determined its structure by cryo-EM (Fig. 4c, Extended Data Fig. 13). Remarkably, our cryo-EM structures revealed an entirely distinct two-enzyme assembly that is extensively reorganized relative to the second-strand cleavage complex (Fig. 4d-e, Extended Data Figs. 14-15, Supplementary Movie 2). Despite this large-scale rearrangement, subunit A remains anchored to the upstream insertion intermediate (Extended Data Fig. 16), whereas subunit B remains associated with the downstream target DNA.

The most striking change occurs in the recruited enzyme. In this synthesis complex, the second-strand cDNA enters the reverse-transcriptase active site of subunit B, positioning its 3′ end for extension (Fig. 4c-f). Thus, the recruited R2 enzyme that supplies the nuclease active site for opposite-strand cleavage is retained in the complex and redeployed as the polymerase for complementary-strand synthesis. Subunit A, in contrast, continues to engage the upstream target region, preserving the overall asymmetry of the handoff complex.

This arrangement divides the insertion intermediate into two functionally distinct regions (Fig. 4e-g). Upstream, subunit A stabilizes the annealed cDNA product, whereas downstream, subunit B engages the primer-template junction for complementary-strand synthesis. The two regions are connected by a poorly ordered segment of intervening first-strand cDNA, providing the conformational flexibility needed for the downstream nucleic acid to adopt the distinct geometries required by subunit B during synthesis (Fig. 4e,g).

Thus, complementary-strand synthesis is achieved not by release and rebinding of the R2 machinery or a host polymerase, but by remodeling of the existing two-enzyme complex, where the recruited subunit is repositioned to engage the complementary-strand primer in its reverse-transcriptase active site, revealing how the two-enzyme handoff progresses from cleavage to DNA synthesis.

### A large-scale reorganization switches recruited enzyme from nuclease to polymerase

How does the recruited R2 enzyme transition from opposite-strand cleavage to complementary-strand synthesis? Alignment of the cleavage and synthesis complexes on the anchored subunit A revealed that this transition is driven by a large-scale reorganization of subunit B rather than by a local rearrangement at either active site (Fig. 5a). Between the two states, subunit B rotates by approximately 117°, moving its endonuclease domain away from the second-strand cleavage site while bringing its reverse-transcriptase domain into position to engage the complementary-strand primer.

**Fig. 5.**
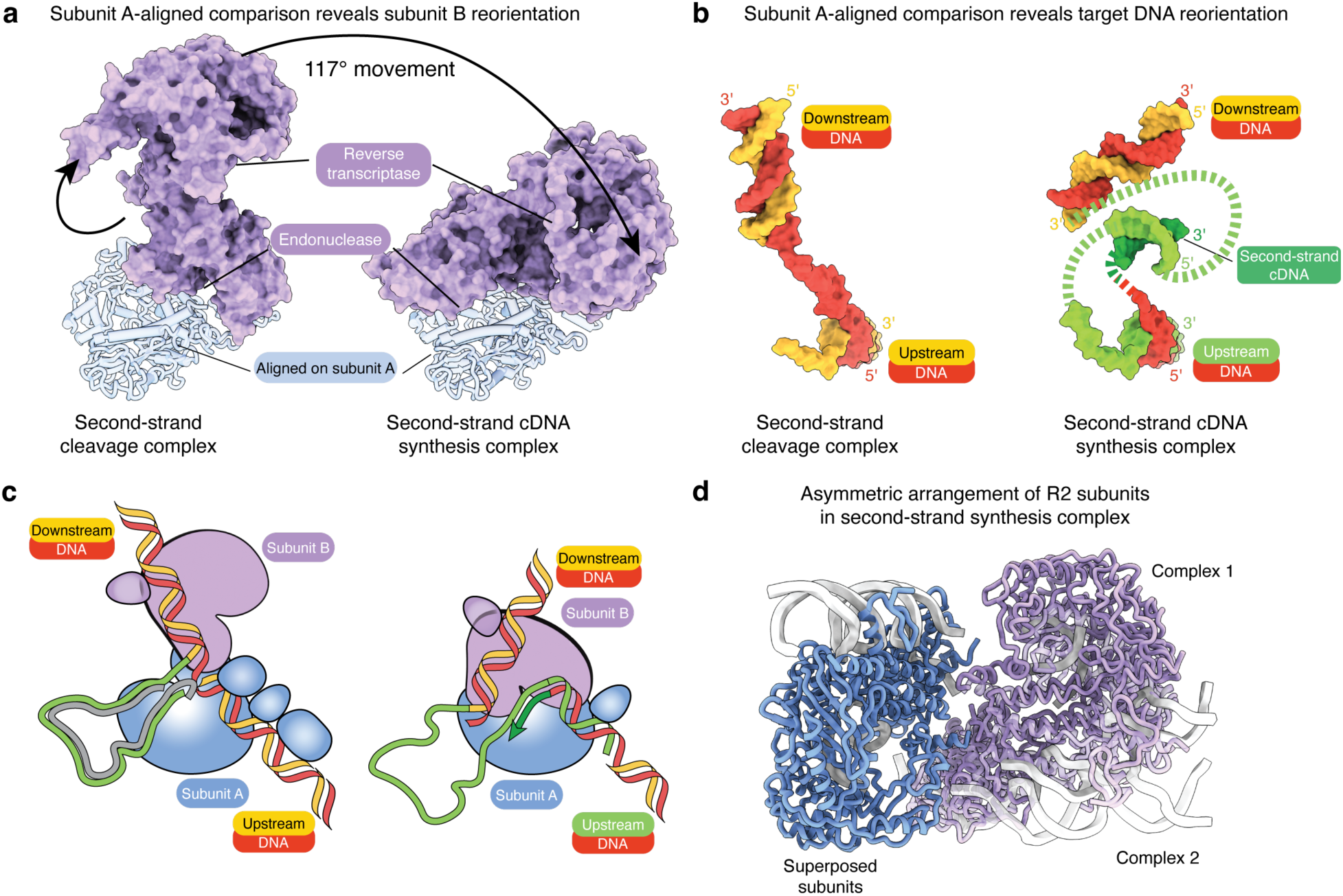
Large-scale reorganization switches the recruited R2 enzyme from nuclease to polymerase. **(a)** Subunit A-aligned comparison of the opposite-strand cleavage and complementary-strand synthesis complexes. Subunit B undergoes an approximately 117° reorientation between the two states, moving its RLE domain away from the cleavage site while repositioning its reverse-transcriptase domain toward the complementary-strand primer. **(b)** Comparison of nucleic-acid conformations in the cleavage and synthesis states. The downstream target DNA is repositioned together with subunit B, while the synthesis state additionally accommodates the upstream cDNA duplex and extending complementary-strand cDNA. **(c)** Schematic model of the transition from opposite-strand cleavage to complementary-strand synthesis. Subunit A remains anchored to the upstream insertion intermediate, whereas subunit B and the downstream DNA undergo a coordinated reorganization that disengages the nuclease configuration and positions the complementary-strand primer within the reverse-transcriptase active site. **(d)** Structural comparison of subunits A and B in the synthesis complex. Superposition of the two R2 molecules highlights the persistent asymmetry of the handoff complex: the initiating and recruited enzymes occupy nonequivalent conformations and engage distinct regions of the nucleic-acid intermediate during complementary-strand synthesis.

The target DNA is remodeled together with subunit B. In the cleavage state, the downstream DNA is directed into the endonuclease active site of the recruited enzyme. In the synthesis state, this arrangement is dismantled: the downstream duplex remains engaged with subunit B but adopts a new trajectory, while the primer-template junction formed by the second-strand primer and first-strand cDNA is positioned within the reverse-transcriptase core (Fig. 5b,c). The transition therefore involves coordinated repositioning of both subunit B and its DNA substrate, converting a cleavage-competent architecture into a synthesis-competent one.

Throughout this reorganization, subunit A remains anchored to the upstream insertion product, providing a fixed point around which the recruited enzyme and downstream DNA are repositioned. The two-enzyme complex is therefore maintained while the catalytic role of subunit B changes. Despite this extensive rearrangement, the complex remains asymmetric: the two R2 molecules retain distinct relationships with the nucleic-acid intermediate rather than converging on equivalent conformations (Fig. 5d).

Together, these structures define the molecular basis of the two-enzyme handoff. The recruited enzyme is first positioned as a nuclease to cleave the opposite DNA strand and is then repurposed through a large-scale conformational transition into the polymerase that synthesizes the complementary DNA strand. Thus, R2 completes TPRT by sequentially redeploying two catalytic activities of the same recruited enzyme within a dynamic complex. This dynamic division of labor provides a mechanism by which a compact non-LTR retrotransposon coordinates the reactions required to convert a first-strand TPRT intermediate into a double-stranded DNA insertion.

## Discussion

### A two-enzyme handoff completes target-primed reverse transcription

Non-LTR retrotransposons face a fundamental problem: the first-strand cDNA must remain productively engaged with the genomic target while the remaining reactions required to generate a double-stranded DNA insertion are completed^1^. How this transition occurs has remained a long-standing mechanistic question, with models invoking repositioning or reuse of the initiating retrotransposon enzyme, recruitment of an additional retrotransposon enzyme, or completion by host factors^10,13,18,23,27–29^. Our results resolve this open question by revealing that R2 completes TPRT through an asymmetric two-enzyme handoff. The initiating R2 enzyme remains anchored to the first-strand intermediate, while a second R2 molecule is recruited to carry out successive reactions on the opposite DNA strand (Fig. 6). This recruited enzyme first provides the nuclease activity for opposite-strand cleavage and subsequently undergoes a large-scale structural reorganization that positions its reverse-transcriptase domain for complementary-strand synthesis. Our biochemical results further demonstrate that R2 itself catalyzes complementary-strand synthesis, establishing a direct role for the retrotransposon machinery in both phases of DNA synthesis. Thus, completion of TPRT is achieved through a division of labor in which two copies of the same multifunctional enzyme perform distinct and coordinated catalytic roles.

**Fig. 6.**
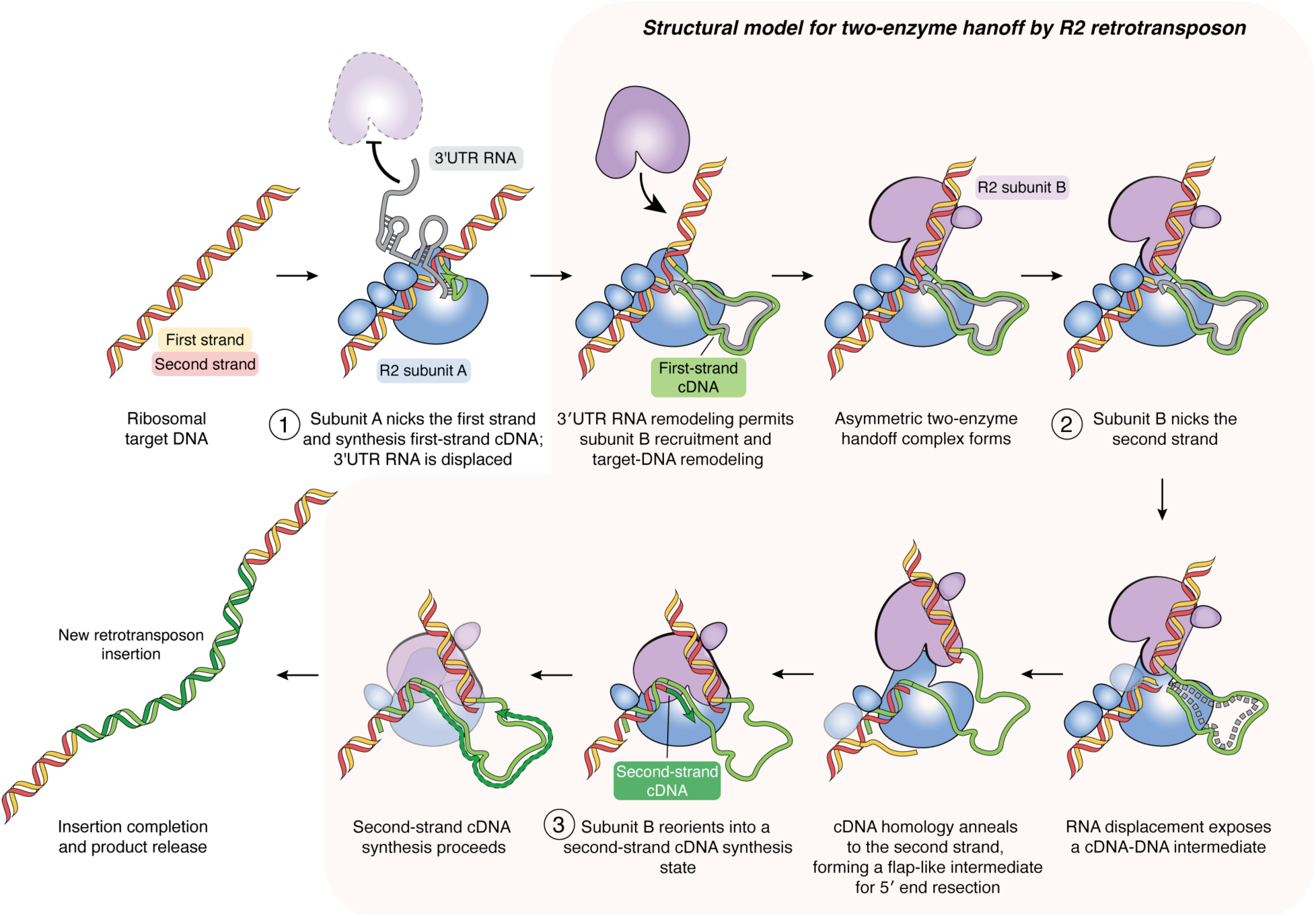
Structural model for TPRT completion by a two-enzyme R2 handoff mechanism. Following target recognition, first-strand cleavage, and reverse transcription by the initiating R2 enzyme, remodeling of the 3′ UTR RNA exposes the surface required to recruit a second R2 molecule. The resulting asymmetric two-enzyme complex retains subunit A on the first-strand TPRT intermediate while subunit B engages the downstream target DNA and catalyzes opposite-strand cleavage. Processing of the post-cleavage intermediate, including first-strand 5′ resection and annealing of nascent cDNA to upstream target-DNA homology, generates a synthesis-competent substrate. Subunit B then undergoes a large-scale reorientation that disengages the cleavage configuration and positions the complementary-strand primer within its reverse-transcriptase active site. Complementary-strand synthesis can subsequently proceed to generate the double-stranded DNA product. Thus, R2 completes TPRT through an ordered pathway of RNA remodeling, enzyme recruitment, opposite-strand cleavage, target DNA processing, and catalytic repurposing of the recruited enzyme from nuclease to polymerase.

The structural pathway reveals how this division of labor is established and maintained. Recruitment of the second R2 molecule provides access to the opposite DNA strand, while the geometry of the two-enzyme assembly positions its endonuclease active site at a defined offset from the first nick. Although the use of separate nuclease active sites superficially resembles systems such as FokI^30,31^ (Fig. S17), R2 employs a distinct mechanism in which the second enzyme is recruited following first-strand synthesis and subsequently repurposed for a different catalytic reaction. Rather than dissociating after cleavage, the recruited enzyme remains associated with the DNA intermediate and undergoes a major conformational transition that repositions its reverse-transcriptase domain to engage the complementary-strand primer. The resulting division of labor is therefore both spatial and temporal: the two R2 molecules occupy nonequivalent positions within the assembly, while the recruited enzyme transitions from a nuclease to a polymerase state as TPRT progresses.

### Nucleic-acid remodeling directs progression through retrotransposition

Another principle emerging from our work is that progression through TPRT is controlled by changes in the architecture of the nucleic-acid intermediate. During initiation, the structured 3′ UTR RNA occludes the surface later used to recruit subunit B (Fig. 6, step 1). First-strand synthesis remodels this RNA, exposing the interface required for two-enzyme assembly and thereby coupling completion of reverse transcription to opposite-strand cleavage (Fig. 6, step 2). A second transition follows cleavage. Although the second nick generates the primer terminus required for DNA synthesis, this intermediate is not itself competent for robust complementary-strand synthesis. Processing of the first DNA strand instead creates the substrate state that engages the R2 reverse transcriptase, likely by promoting annealing of nascent cDNA to upstream target homology and reorganizing the DNA into a productive primer-template geometry (Fig. 6, step 3). RNA and DNA remodeling therefore act as sequential checkpoints that control access to distinct catalytic states of the R2 machinery.

### Dynamic reuse expands the catalytic repertoire of a compact retrotransposon

The R2 handoff illustrates how a compact mobile element can expand its catalytic repertoire without encoding additional proteins. R2 combines nuclease and reverse-transcriptase activities within a single polypeptide, but these activities are not simply reused by one static enzyme. Instead, multiple copies of the same protein occupy distinct positions within the insertion intermediate, and one copy is repurposed sequentially across different catalytic states. This provides a mechanism for carrying out geometrically incompatible reactions while preserving engagement with the partially inserted product.

Whether other non-LTR retrotransposons use related strategies remains unknown. Elements such as LINE-1 may rely more extensively on host factors or distinct higher-order assemblies^32–34^, but the mechanism described here raises the broader possibility that dynamic deployment of multifunctional retrotransposon proteins helps overcome the topological constraints imposed by RNA-templated genome insertion. The requirement for a second R2 enzyme also raises an unresolved cellular question: where does the recruited enzyme come from? It could be supplied by a local pool of R2 protein, by neighboring ribonucleoprotein particles, or through recycling from completed or stalled insertion intermediates. Defining how this second enzyme is supplied will be important for understanding how the handoff operates in cells.

### Implications for retrotransposon-based genome engineering

The ordered transitions defined here also reveal potential control points for engineering RNA-templated genome insertion. R2-based systems can already write long RNA-encoded sequences into genomic DNA without a donor DNA template, but incomplete or aberrant pathway progression can generate truncated insertion products^8,9,19,35^. Our results identify several steps that may influence both insertion efficiency and product completeness, including recruitment of the second enzyme, positioning of opposite-strand cleavage, first-strand DNA processing, and entry into complementary-strand synthesis. In particular, inefficient progression into complementary-strand synthesis could provide a mechanistic basis for incomplete product formation. Engineering these transitions, potentially including deliberate coordination of distinct enzymatic modules^36,37^, could provide routes to reduce truncation, improve completion of insertion, control product architecture, and extend the programmability of retrotransposon-derived genome-writing systems.

## Extended Data Information

Extended Data containing figures 1 to 17, tables 1 to 4 and supplementary movies 1 to 2 can be found online.

## Author contributions

A.T. supervised the project. A.T., H.N.G. and D.W.S. designed the experiments. A.T. and H.N.G. purified proteins, prepared the cryo-EM samples, collected and analyzed the cryo-EM data. H.N.G., D.W.S. and A.T. performed the biochemical assays. H.N.G. performed the biophysical assays. A.T. and H.N.G. wrote and revised the manuscript.

## Competing interests

Authors declare that they have no competing interests.

## Acknowledgments

We thank Sam Sternberg, Uttiya Basu, Stavros Lomvardas and members of the Thawani laboratory for valuable discussions and critical reading of the manuscript, Kathy Collins and Eva Nogales for early discussions that motivated our work, Alex de Marco, Joshua Mendez, Zephan Melville and Robert Grassucci at the Columbia Cryo-EM Facility and New York Structural Biology Center for assistance with cryo-EM data acquisition. We acknowledge the following funding sources: Damon Runyon-Dale F. Frey Award DFS-69-26 (A.T.), Burroughs Wellcome Fund Career at Scientific Interface Award 1371885 (A.T.), Columbia Initiative in Cell Engineering and Therapy Exploratory Grant (A.T.), Feldstein Medical Foundation (A.T.), and generous start-up funds from the Columbia University Irving Medical Center (A.T.).

## Methods

### Protein constructs, expression and purification

Codon-optimized R2 ORFs were adapted from a previous work^24^. Briefly, the R2Tg ORF cloned into a pET45b vector with N-terminal His14-MBP-bdSUMO tags and C-terminal TwinStrep for bacterial expression was a gift from A. Rodríguez-Vargas (Kathy Collins lab). The protein mutations made in this study including R1044A, Y1090A, Δcat-loop, loop-mutant, ΔZnF3-2, ΔN and EN-dead mutants were generated from this plasmid by KLD cloning (New England Biolabs). The Δcat-loop mutant changes residues KEPHIRDSNKELYKPD_1054_ to GGGSAGG. The loop-mutant maintained the loop length and key active site residues within the endonuclease domain whereas residues HIRDSNKELYK_1052_ were mutated to GGGGSAGGAGS. R2Tg ΔZnF3-2 mutant is missing the N-terminal amino acids M1-C61 and R2Tg ΔN is missing the N-terminal amino acids M1-E198. R2Tg EN-dead construct we used is D1067N. Protein constructs are provided in Table 1.

R2 plasmids were transformed into Novagen Rosetta2 *E. coli* and expressed in Terrific Broth media. The cells were grown up to optical density (O.D.) 1.0-1.3 at 37°C and protein expression was induced with 0.35 mM IPTG at 20°C for 15-20 hours.

The cells were lysed in the binding buffer: 25 mM Na-HEPES pH 7.5, 1 M sodium chloride (NaCl), 10% glycerol, 6 mM beta-mercaptoethanol (BME), 0.1% NP-40, supplemented with 0.2 mM phenylmethylsulfonyl fluoride (PMSF), Protease Inhibitor Cocktail (Sigma) and 1 μg/μl DNase I. Pelleted cells from 2-4L of *E. coli* culture were lysed with sonication (Fisherbrand) for 15 minutes and the lysate was clarified by centrifugation at 25,000 x g using a JA-14.50 fixed angle rotor (Beckman Coulter) for 25 minutes. The clarified lysates were incubated with 500 μl slurry of StrepCaptureXP FF resin (Genscript) or StrepXT resin (IBA) for 2 hours at 4°C. The resin was washed with 100 ml of binding buffer and R2 proteins were eluted by incubating with elution buffer (25 mM Na-HEPES pH 7.5, 500 mM NaCl, 10% glycerol, 6 mM BME, 0.01% NP-40) supplemented with 75 mM biotin for 1 hour at 4°C. The eluates from strep-tactin affinity were subjected to further purification on a HiTrap Heparin HP 1 ml column (Cytiva) to remove contaminating nucleic acids. The heparin column was equilibrated with a buffer containing 20 mM HEPES-Na pH 7.5, 300 mM NaCl, 10% glycerol, 6 mM BME, and 0.01% NP-40, and protein was eluted with a gradient of 300 mM to 2 M NaCl. Peak elution fractions were analyzed on SDS PAGE, concentrated, flash frozen in liquid and stored in −80°C. For initial cryo-EM analysis of the post-second nick complex, the R2 proteins were purified with Strep-tactin Superflow Plus resin (Qiagen) and eluted with elution buffer containing 7.5 mM desthiobiotin. Proteins were flash frozen in liquid nitrogen and stored in −80°C.

Protein concentrations were determined by densitometry analysis of Coomassie blue stained gels relative known bovine serum albumin standards.

### RNA transcription and purification

Nucleic acid sequences used in this study are provided in Table 2. For *in vitro* assays, 3′UTR sequences of the R2 retrotransposons were PCR amplified from parent vectors to include the T7 RNA polymerase promoter. All RNAs were transcribed with T7 RNA polymerase in 40-60 μl reactions with HiScribe T7 High Yield RNA Synthesis Kit (NEB) for 5 hours at 37°C. Template DNA was removed with DNase RQ1 (Promega), and RNA was separated on a 5-9% denaturing polyacrylamide gel. Full-length RNA was excised and eluted with RNA elution buffer (300 mM NaCl, 10 mM Tris pH 8.0, 0.5% SDS, 5 mM EDTA) overnight at 4°C. The RNA was supplemented with 25 μg glycogen, precipitated with 100% ethanol, centrifuged, and washed with 70% ethanol, and air dried. RNA was supplemented with 1 μl RNase-OUT (Invitrogen) prior to storage at −20°C. Integrity of purified RNA was verified on denaturing urea-PAGE and SYBR Gold nucleic acid gel stain (Thermo Scientific) detected by scanning with Typhoon 5 (Cytiva).

### Preparation of DNA substrates for *in vitro* TPRT, second-nick and second-strand synthesis assays

Oligonucleotide duplex strands (IDT) used in this study have a 3’ phosphate block to prevent cDNA synthesis without target site nicking. Target DNA for *in vitro* assays is a 76-bp duplex with both of its strands labeled on their 5′ ends with fluorescent dyes that had non-overlapping emission spectra. For the first-strand the sequence is

5’Cy5 TTAGATGACGAGGCATTTGGCTACCTTAAGAGAGTCATAGTTACTCCCGCCGTTTACCCGCGCTTCACAGCTGAAA 3’Phos

The second-strand is 5’FAM TTTCAGCTGTGAAGCGCGGGTAAACGGCGGGAGTAACTATGACTCTCTTAAGGTAGCCAAATGCCTCGTCATCTAA 3’Phos.

Y-DNA was derived from the 76-bp duplex to mimic nucleic acid scaffold after first-strand cDNA synthesis. The second-strand is 5’FAM TTTCAGCTGTGAAGCGCGGGTAAACGGCGGGAGTAACTATGACTCTCTTAAGGTAGCCAAATGCCTCGTCATCTAA 3’Phos.

The upstream first-strand after cDNA synthesis is TTTCAGCTGTGAAGCGCGGGTAAACGGCGGGAGTAACTATGACTCTCTTAAGG 3’Phos

The downstream first-strand after cDNA sequence is TTAGATGACGAGGCATTTGGCTATTTTCCGAACACATATAATTAATATATGTTCCTTTTCCGGGTTAAGTAAAGGTGGCCCGTCCACCTTG paired with *Gf_short_* 3’UTR RNA with 5-nt homology to downstream target ribosomal DNA (rDNA), G CAAGGUGGACGGGCCACCUUUACUUAACCCGGAAAAGGAACAUAUAUUAAUUAUAUGUGUUCGGAAAAUAGCC.

Second-strand synthesis scaffold was derived from the Y-DNA scaffold to mimic nucleic acid scaffold at the initiation of second-strand cDNA synthesis after 3’UTR displacement and second-strand nicking. The pre-nicked second-strand with a short cDNA extension is 5’FAM TTTCAGCTGTGAAGCGCGGGTAAACGGCGGGAGTAACTATGACTCTCTTAAGCAAGGTGGACGGGCCACCT. The downstream first-strand after cDNA synthesis sequence is TTAGATGACGAGGCATTTGGCTATTTTCCGAACACATATAATTAATATATGTTCCTTTTCCGGGTTAAGTAAAGGTGGCCCGTCCACCTTGCTTAAGAGAGTCATAGTTACTCCCGC. The upstream first-strand sequence with 31-nt resection at 5’ end is CCCGCGCTTCACAGCTGAAA 3’Phos. The downstream second-strand is GGTAGCCAAATGCCTCGTCATCTAA 3’Phos.

For cryo-EM complex assembly, the second-strand of Y-DNA and second-strand synthesis scaffold was labeled with 5’ desthiobiotin label instead of 5’ FAM. Altered DNA sequences used in biochemical assays are provided in Table 2.

To improve purity and reduce background signal, we size selected and purified each DNA strand using a 6-9% denaturing urea-PAGE gel following the same approach as for extracting RNA (see RNA transcription and purification). The oligos were stored in dH_2_O and diluted to equimolar stock concentration of 25-50 μM each for annealing. Annealing was performed by heating the oligo mixture to 95°C for 3 minutes and gradually cooled to 4°C over 2 hours using a thermocycler. Annealed substrates were stored at −20°C until use. All nucleic acid sequences used in this study are provided in Table 2.

### First-strand synthesis and second-strand nicking reactions

First-strand TPRT reactions were assembled on ice in a volume of 20 μL with final concentrations of 25 mM Tris-HCl pH 7.5, 150 mM KCl, 5 mM DTT, 5 mM MgCl_2_, 2% w/v PEG-6000, 20 nM target DNA duplex, 500 nM template RNA, with or without 0.5 mM dNTPs as specified, and 50 nM bacterially expressed protein. To assay for divalent metal ions, 5 mM MgCl_2_ was substituted with 5 mM MnCl_2_ or 5 mM CaCl_2_ in the final buffer. Second-nicking reactions were assembled on ice in a volume of 20 μL with final concentrations of 25 mM Tris-HCl pH 7.5, 150 mM KCl, 5 mM DTT, 5 mM MgCl_2_, 2% w/v PEG-6000, 20 nM Y-DNA duplex, with or without 0.5 mM dNTPs as specified, and 50 nM bacterially expressed protein. Protein was added last in the reactions. Reactions were incubated at 37 °C for 15 minutes.

First-strand synthesis and second-strand nicking were immediately stopped with 80 μL of stop solution (50 mM Tris-HCl pH 7.5, 20 mM EDTA, 0.2% SDS). Product DNA was purified by phenol-chloroform-isoamyl alcohol (Thermo Fisher, BP17521-100) extraction and ethanol precipitation with 10 μg glycogen as carrier with snap-freezing with liquid nitrogen. Samples were pelleted at 25,000 x g for 30 minutes at 4°C and pellets washed with 70% (v/v) ethanol, resuspended in 20 μL 0.5x formamide loading dye (95% v/v deionized formamide, 0.025% w/v bromophenol blue, 5 mM EDTA pH 8.0). Samples were incubated at 95 °C for 3 minutes then placed on ice before loading on a denaturing urea-PAGE gel (9% acrylamide/bis 19:1, 7 M urea, 0.6x TBE). Gel scans used a Typhoon 5 (Cytiva) for detection of fluorescent dyes. Size markers were detected by performing a subsequent gel scan after 1-minute incubation with SYBR Gold stain (Thermo Fisher, S11494). ImageJ was used to analyze signal intensity of products indicated.

### Second second-strand cDNA synthesis reactions

Second-strand cDNA synthesis reactions were assembled on ice in a volume of 20 μL with final concentrations of 25 mM Tris-HCl pH 7.5, 150 mM KCl, 5 mM DTT, 5 mM MgCl_2_, 2% w/v PEG-6000, 20 nM rDNA scaffold, 0.5 mM dNTPs as specified, and 50 nM bacterially expressed protein. Protein was added last in the reactions. Reactions were incubated at 37 °C for 1.5 hours. The reactions were stopped with 80 μL of stop solution and processed as described above.

For radioactive labeled second-strand cDNA synthesis assays, the top strand was 5′ labelled with ^32^P γ-ATP (Perkin Elmer) using T4 PNK (NEB). Unlabeled nucleotide was removed using a spin column (Cytiva). Target DNA was annealed and second-strand cDNA synthesis reaction was performed as described above. After gel electrophoresis was performed on a 9% urea-PAGE gel, the gel was dried, exposed to a phosphor imaging screen and imaged using the Typhoon Trio (Cytiva) system.

### Mass photometry

For mass photometry analysis of *apo* proteins, proteins purified and stored after Heparin chromatography were thawed and diluted into pre-filtered phosphate buffer saline (10 mM phosphate buffer, 138 mM NaCl, and 2.7 mM KCl, pH 7.4). Movies were recorded on a OneMP mass photometer (Refeyn) for 60 seconds with AquireMP software and analyzed with DiscoverMP software.

For all other samples, the samples were prepared with a pulldown strategy before mass photometry analysis. Second-strand cleavage complexes were assembled in a 300 μl volume by incubating 150 nM of pre-annealed Y-DNA, 500 nM of R2Tg proteins, 1 μg/mL bdSENP1 protease, 25 μM of 2′,3′-dideoxycytidine (ddCTP) in CaCl_2_ pulldown buffer (25 mM HEPES-KOH pH 7.9, 400 mM potassium acetate, 10 mM calcium chloride, 1 mM TCEP). The complex was assembled on a rotator and incubated for 30 minutes at 37 °C. 20 μl slurry of Streptavidin Mag Sepharose beads (Cytiva, catalog 28985799) was pre-washed and incubated with the pulldown reaction at room temperature for 30 minutes. The flowthrough was removed, beads were washed twice with 150 μl buffer and complexes were eluted at 37 °C for 30 minutes by incubating with 75 mM biotin (IBA) in 30 μL pulldown buffer containing CaCl_2_.

Post-second-nick complexes were assembled in a 300 μl volume by incubating 150 nM of pre-annealed Y-DNA, 500 nM of R2Tg proteins, 1 μg/mL bdSENP1 protease, 25 μM of 2′,3′-dideoxycytidine (ddCTP) in MgCl_2_ pulldown buffer (25 mM HEPES-KOH pH 7.9, 400 mM potassium acetate, 10 mM magnesium chloride, 1 mM TCEP). The complex was assembled on a rotator and incubated for 30 minutes at 37 °C. 20 μl slurry of Streptavidin Mag Sepharose beads was pre-washed and incubated with the pulldown reaction at room temperature for 30 minutes. The flowthrough was removed, beads were washed twice with 150 μl buffer and complexes were eluted at 37 °C for 30 minutes by incubating with 75 mM biotin (IBA) in 30 μL pulldown buffer containing MgCl_2_.

TPRT initiation complexes were assembled in a 300 μl volume by incubating 150 nM of 76-bp double-stranded DNA pre-nicked on the first-strand, 500 nM of R2Tg proteins, 500 nM of *Gf_short_* 3’UTR RNA, 1 μg/mL bdSENP1 protease, 25 μM of 2′,3′-dideoxythymidine (ddTTP) in MgCl_2_ pulldown buffer (25 mM HEPES-KOH pH 7.9, 400 mM potassium acetate, 10 mM magnesium chloride, 1 mM TCEP). The complex was assembled on a rotator and incubated for 30 minutes at 37 °C. 20 μl slurry of Streptavidin Mag Sepharose beads was pre-washed and incubated with the pulldown reaction at room temperature for 30 minutes. The flowthrough was removed, beads were washed twice with 150 μl buffer and complexes were eluted at 37 °C for 30 minutes by incubating with 75 mM biotin (IBA) in 30 μL pulldown buffer containing MgCl_2_.

Pulldown eluates were diluted into pre-filtered phosphate buffer saline (10 mM phosphate buffer, 138 mM NaCl, and 2.7 mM KCl, pH 7.4). Different dilution factors were utilized to obtain a total of 2000-4000 counts. Movies were recorded on a OneMP mass photometer (Refeyn) for 60 seconds with AquireMP software and analyzed with DiscoverMP software. For pulldown samples, control mass photometry analyses on Y-DNA, 76-bp pre-nicked dsDNA and *Gf_short_* 3’UTR RNA was also performed to identify which peaks correspond to free nucleic acid species.

### Size exclusion of R2 complexes

Size exclusion of second-strand cleavage complex and post-second-nick complexe were performed as follows. R2Tg END (for second-strand cleavage complex) or wild-type (for post-second-nick complex) protein at 1-1.2 μM final concentration with 3.6 μM of 76-bp Y-DNA with 80 μM of 2′,3′-dideoxycytidine (ddCTP) in Ca^2+^ (for second-strand cleavage complex) or Mg^2+^ buffer (for post-second-nick complex). The complexes were assembled by incubating at 37 °C for 1 hour. After 1 hour, the mixture was clarified in a table-top centrifuge at 25,000 x g for 1 minute.

500 μl clarified sample was loaded onto a Superose 6 10/300 Increase column (Cytiva) on ÄKTA Pure 25T instrument. The gel filtration run was performed in second-strand cleavage complex buffer (20mM Na-HEPES, 300mM NaCl, 5mM CaCl_2_, 1mM TCEP, pH 7.5) or post-second-nick buffer (20mM Na-HEPES, 300mM NaCl, 5mM MgCl_2_, 1mM TCEP, pH 7.5) and absorbance at 260 nm and 280 nm were monitored simultaneously. 300 μl fractions were collected for 1 column volume and fractions corresponding to 13.7-17.0 ml elution volume were analyzed on an SDS-PAGE and denaturing urea-PAGE gels simultaneously. The denaturing urea-PAGE samples were prepared using PCI extraction and ethanol precipitation as described above (see TPRT reactions).

High-molecular-weight gel filtration standards included a mixture of thyroglobulin, ferritin, aldolase and ovalbumin. A void marker (blue-dextran) was used to estimate the void volume. Standards used to estimate the Stoke’s radii of eluted proteins in the same buffer that was used for the corresponding size-exclusion chromatography run.

### Assembly of second-strand cleavage and post-second-nick complexes for cryo-EM analyses

The 76-bp Y-DNA target with 5′ desthiobiotin-labelled second strand was annealed separately. Second-strand cleavage complex was assembled by incubating 125 nM of pre-annealed Y-DNA, 200-500 nM of R2Tg END protein, 1 μg/mL bdSENP1 protease (Addgene plasmid 104962) in 1ml total volume in pulldown buffer (25 mM HEPES-KOH pH 7.9, 400 mM potassium acetate, 10 mM calcium chloride, 1 mM TCEP). The complex was assembled on a rotator and incubated for 30 minutes at 37 °C. 60 μl slurry of Streptavidin Mag Sepharose beads (Cytiva, catalog 28985799) was pre-washed and incubated with the pulldown reaction at room temperature for 30-45 minutes. The flowthrough was removed, and the beads were incubated with 500 nM of R2Tg ΔN END protein and 1 μg/mL bdSENP1 protease for 40 minutes at room temperature. The beads were then washed twice with 100 μL pulldown buffer. The elution was performed for 30 minutes at 37 °C in the presence of 75 mM biotin (IBA) in 30 μL pulldown buffer containing CaCl_2_.

Post-second-strand nick complex was assembled by incubating 125 nM of pre-annealed Y-DNA, 200-500 nM of R2Tg wild-type protein, 1 μg/mL bdSENP1 protease and 25 μM of 2′,3′-dideoxycytidine (ddCTP) in 1ml total volume in pulldown buffer (25 mM HEPES-KOH pH 7.9, 400 mM potassium acetate, 10 mM magnesium acetate, 1 mM TCEP). The complex was assembled on a rotator and incubated for 30 minutes at 37 °C. 60 μl slurry of Streptavidin Mag Sepharose beads (Cytiva, catalog 28985799) was pre-washed and incubated with the pulldown reaction at room temperature for 30-45 minutes. The flowthrough was removed, and the beads were washed twice with 100 μL pulldown buffer. The elution was performed for 30 minutes at 37°C in the presence of 75 mM biotin (IBA) in 30 μL pulldown buffer containing magnesium acetate and supplemented with 25 μM ddCTP.

The input, flowthrough, washes and elution samples were analyzed on an SDS PAGE and denaturing urea-PAGE gels and stained with Coomassie blue and SYBR Gold (ThermoFisher) stains, respectively. The denaturing urea-PAGE samples were prepared using PCI extraction and ethanol precipitation as described above. The concentration of the eluted protein complex was measured on Nanodrop Ultra (ThermoFisher). The complex was diluted to a final concentration of 0.25-0.35 μg /μl in the respective pulldown buffer and directly applied to graphene oxide-coated EM grids for cryo-EM sample preparation.

### Assembly of second-strand cDNA synthesis complexes for cryo-EM analyses

The second-strand synthesis complex was assembled by incubating 125 nM of pre-annealed desthiobiotin labeled DNA scaffold, 1.2 μM of R2Tg END protein, 1 μg/mL bdSENP1 protease in 600 μl total volume in pulldown buffer (25 mM HEPES-KOH pH 7.9, 300 mM potassium acetate, 10 mM CaCl_2_, 1 mM TCEP). The complex was assembled on a rotator and incubated for 30 minutes at 37 °C. 36 μl slurry of Streptavidin Mag Sepharose beads (Cytiva, catalog 28985799) was pre-washed and incubated with the pulldown reaction at room temperature for 40 minutes. The flowthrough was removed, and the beads were washed twice with 150 μL pulldown buffer. The elution was performed for 30 minutes at 37 °C in the presence of 75 mM biotin (IBA) in 20 μL pulldown buffer containing CaCl_2_.

The input, flowthrough, washes and elution samples were analyzed on an SDS PAGE and denaturing urea-PAGE gels and stained with Coomassie blue and SYBR Gold (ThermoFisher) stains, respectively. The denaturing urea-PAGE samples were prepared using PCI extraction and ethanol precipitation as described above. The concentration of the eluted protein complex was measured on Nanodrop Ultra (ThermoFisher). The complex was diluted to a final concentration of 0.3-0.4 μg/μl in the respective pulldown buffer and directly applied to graphene oxide-coated EM grids for cryo-EM sample preparation.

### Cryo-EM grid preparation and data collection

Preparation of graphene oxide grids was adapted from our previous protocols^24,33,38^. Briefly, Quantifoil Au/Cu R1.2/1.3 grids 300-mesh (Quantifoil, Micro Tools GmbH, Germany) were cleaned by applying two drops of chloroform, then glow discharged. 4 μL of 1mg/mL polyethylenimine HCl MAX Linear Mw 40k (PEI, Polysciences) in 25 mM K-HEPES pH 7.5 was applied to the grids, incubated for 2 minutes, blotted away, washed twice with H_2_O, and dried for 15 minutes on Whatman paper. Graphene oxide (Sigma, 763705) was diluted to 0.2 mg/mL in H_2_O, vortexed for 30 seconds, and precipitated at 1,500 xg for 60 s. 4 μL of supernatant was applied to the PEI treated grids, incubated for 2 minutes, blotted away, washed twice with 4 μL H_2_O each, and dried for 15 minutes on Whatman paper before using for grid preparation. 4 μL of R2 complex was applied to the freshly prepared graphene oxide coated grid and incubated for 30-60 s at 12 °C and 100% humidity in a Vitrobot Mark IV (ThermoFisher). The grid was then blotted for 1.5 s with a blot force of 2 and vitrified by plunging into liquid ethane.

For the second-strand cleavage complex, micrographs were collected on a Titan Krios microscope (ThermoFisher) G3i with a BIO Quantum Energy Filter operated at 300 keV and equipped with a K3 Summit direct electron detector (Gatan). 28,189 movies were recorded with the stage positioned in-plane (0° tilt) using the program SerialEM and the staged titled with 30° tilt at a nominal magnification of 81,000x in non-super-resolution and non-correlated double sampling (non-CDS) mode to boost acquisition rate. The pixel size of 1.07 Å/pixel was used with a defocus range of −1.5 μm to −2.5 μm. The electron exposure was about 50 e^-^/Å^2^. Each movie stack contained 50 frames.

For the post-second-nick complex, micrographs were collected on a Titan Krios microscope (ThermoFisher) G3i with a BIO Quantum Energy Filter operated at 300 keV and equipped with a K3 Summit direct electron detector (Gatan). 31,654 total movies were recorded with the stage positioned in-plane (0° tilt) using the program SerialEM and the staged titled with 30° tilt at a nominal magnification of 81,000x in non-super-resolution and non-correlated double sampling (non-CDS) mode to boost acquisition rate. The pixel size of 1.07 Å/pixel was used with a defocus range of −1.5 μm to −2.5 μm. The electron exposure was about 50 e^-^/Å^2^. Each movie stack contained 50 frames.

For the second strand synthesis complex, micrographs were collected on a Titan Krios microscope (ThermoFisher) G3i with a BIO Quantum Energy Filter operated at 300 keV and equipped with a K3 Summit direct electron detector (Gatan). 53,461 total movies were recorded with the stage positioned in-plane (0° tilt) using the program SerialEM and the staged titled with 30° tilt at a nominal magnification of 81,000x in non-super-resolution and non-correlated double sampling (non-CDS) mode to boost acquisition rate. The pixel size of 1.07 Å/pixel was used with a defocus range of −1.5 μm to −2.5 μm. The electron exposure was about 50 e^-^/Å^2^. Each movie stack contained 50 frames.

### Cryo-EM data processing

All movie frames were motion corrected using MotionCor2^39^ in RELION 5.0.1^40,41^. Contrast transfer function (CTF) parameters for each micrograph were estimated using CTFFIND4.1^42^. Motion corrected micrographs were imported into cryoSPARC v.4.7.1^43^ and particles were picked using Blob Picker. 2D classification and initial 3D classifications were performed in cryoSPARC. Initial models for dimeric and monomeric particles were generated in cryoSPARC and particles were subjected to heterogeneous refinement in cryoSPARC to separate dimer and monomer species.

For the second-strand cleavage complex, 2,152,682 particles after 2D classification were subjected to heterogeneous refinement in cryoSPARC to separate dimer and monomer species. 1,373,893 dimer particles were imported back to RELION, refined with Blush regularization and 3D classification without alignment was performed. The best class displaying clear subunit B density including ZnF1 binding consisted of 307,181 particles, which was refined with Blush regularization to a final resolution of at 3.3 Å. Focused refinement for subunit A on these particles produced a map at 3.2 Å resolution. For subunit B, particle subtraction was performed using a focused mask, and refinement of the subtracted particles produced a reconstruction at 3.5 Å final resolution. For the monomer complex, we noted that a large proportion of our monomer particles were off-centered dimer particles. 778,807 particles from the heterogeneous refinement in cryoSPARC were further classified with 2D classification to remove any dimeric particles. 312,568 particles were imported back to RELION and refined with Blush regularization to produce a final monomer map at 3.5 Å resolution. The ZnF3-2 density was weakly visible in the monomer suggesting that ZnF3-2 gets stabilized through subunit B interaction. Upon focused classification around the ZnF3-2 binding region, we recovered 107,803 particles with low resolution ZnF3-2 density with an overall map resolution of 3.9 Å, whereas the remaining 204,783 particles contained no ZnF3-2 density with an overall map resolution of 3.7 Å.

For post-second-nick complex, 2,114,953 particles after 2D classification were subjected to heterogeneous refinement in cryoSPARC to separate dimer and monomer species. 790,246 dimer particles were imported back to RELION, refined with Blush regularization and 3D classification without alignment was performed. The best class displaying clear subunit B density including ZnF3-2 binding consisted of 85,794 particles, which was refined with Blush regularization to a final resolution of at 3.7 Å. Focused refinement for subunit A on these particles produced a map at 3.4 Å resolution. For subunit B, particle subtraction was performed using a focused mask, and refinement of the subtracted particles produced a reconstruction at 3.5 Å final resolution.

For second-strand synthesis complex, 5,496,463 particles were picked with a Topaz trained picker and subjected to 2D classifications in cryoSPARC to separate dimer species. 194,137 dimer particles were imported back to RELION, refined with Blush regularization to generate a 3.8 Å overall map resolution, clearly demonstrating a rearranged subunit B conformation. The two subunits were masked individually with focused masks, and particles subtraction was performed. Subtracted particles were refined with Blush regularization individually and 3D classification was performed to obtain the best particle set. The best reconstruction of subunit A was obtained with 25,768 particles to final 3.9 Å resolution and for subunit B, 177,197 particles were refined to 3.7 Å. The focused maps were aligned onto the overall 3.8 Å rearranged dimer map, resampled to generate a composite second-strand synthesis map in ChimeraX, which was used for model building. All cryo-EM maps were sharpened using DeepEMhancer^44^ trained on high-resolution cryo-EM maps.

### Model building and refinement

Model building was initiated by rigid-body fitting two copies of the previous R2Tg TPRT initiation complex (PDB 9NL3) engaged with rDNA target and 3’UTR RNA into the final cryo-EM density maps using UCSF ChimeraX^45^. The models were first manually inspected in COOT^46^ and then subjected to real space refinement in PHENIX^47^. Amino acid side chains were manually inspected in COOT and modified when needed before another round of real space refinement in PHENIX. Ribosomal DNA target was built starting with the R2Tg TPRT initiation structure. The parts of target DNA target, 3’UTR RNA, first-strand cDNA, second-strand cDNA, particularly the single-stranded target DNA, that did not fit the density were built de novo in COOT. RNA and cDNA sequence was corrected to reflect the sequence used in experimental structures. Parts of the target DNA including the continuous second strand were manually built *de novo* in COOT. Zinc atoms were manually placed in each structure and refined in COOT. The model was subjected to global refinement using iterative rounds of real-space refinements in PHENIX with rotamer and Ramachandran restraints. The complete model was subjected to a final real-space refinement and validation in PHENIX. Model building and validation statistics are listed in Table 3 and Table 4.

## Notes

### Competing Interest Statement

The authors have declared no competing interest.

## References

1. Han, J. S. Non-long terminal repeat (non-LTR) retrotransposons: mechanisms, recent developments, and unanswered questions. Mob DNA 1, 15 (2010).

2. Wells, J. N. & Feschotte, C. A Field Guide to Eukaryotic Transposable Elements. Annu Rev Genet 54, 539–561 (2020).

3. Kazazian, H. H. & Moran, J. V. Mobile DNA in Health and Disease. N Engl J Med 377, 361–370 (2017).

4. Payer, L. M. & Burns, K. H. Transposable elements in human genetic disease. Nat Rev Genet 20, 760–772 (2019).

5. Malik, H. S., Burke, W. D. & Eickbush, T. H. The age and evolution of non-LTR retrotransposable elements. Mol Biol Evol 16, 793–805 (1999).

6. Feng, Q., Moran, J. V., Kazazian, H. H. & Boeke, J. D. Human L1 retrotransposon encodes a conserved endonuclease required for retrotransposition. Cell 87, 905–916 (1996).

7. Lampe, G. D., King, R. T. & Sternberg, S. H. Programmable enzymes for targeted gene insertion. Nat Rev Genet https://doi.org/10.1038/s41576-026-01002-9 (2026) doi:10.1038/s41576-026-01002-9.

8. Zhang, X. et al. Harnessing eukaryotic retroelement proteins for transgene insertion into human safe-harbor loci. Nat Biotechnol https://doi.org/10.1038/s41587-024-02137-y (2024) doi:10.1038/s41587-024-02137-y.

9. Chen, Y. et al. All-RNA-mediated targeted gene integration in mammalian cells with rationally engineered R2 retrotransposons. Cell 187, 4674–4689.e18 (2024).

10. Edmonds, K. K. et al. Structure and biochemistry-guided engineering of an all-RNA system for DNA insertion with R2 retrotransposons. Nat Commun 16, 6079 (2025).

11. Fell, C. W. et al. Reprogramming site-specific retrotransposon activity to new DNA sites. Nature 642, 1080–1089 (2025).

12. Fujiwara, H. Site-specific non-LTR retrotransposons. Microbiol Spectr 3, MDNA3-0001–2014 (2015).

13. Eickbush, T. H. & Eickbush, D. G. Integration, Regulation, and Long-Term Stability of R2 Retrotransposons. Microbiol Spectr 3, MDNA3-0011–2014 (2015).

14. Yang, J., Malik, H. S. & Eickbush, T. H. Identification of the endonuclease domain encoded by R2 and other site-specific, non-long terminal repeat retrotransposable elements. Proc Natl Acad Sci U S A 96, 7847–7852 (1999).

15. Luan, D. D., Korman, M. H., Jakubczak, J. L. & Eickbush, T. H. Reverse transcription of R2Bm RNA is primed by a nick at the chromosomal target site: a mechanism for non-LTR retrotransposition. Cell 72, 595–605 (1993).

16. Luan, D. D. & Eickbush, T. H. RNA template requirements for target DNA-primed reverse transcription by the R2 retrotransposable element. Mol Cell Biol 15, 3882–3891 (1995).

17. Hassan, N. T. et al. Lineage-specific evolution, structural diversity, and activity of R2 retrotransposons in animals. Genome Biol https://doi.org/10.1186/s13059-026-04073-3 (2026) doi:10.1186/s13059-026-04073-3.

18. Luo, S., Chen, Q., Chen, Y. & Li, W. Biology and utilization of R2 retrotransposons. RNA Biol 22, 1–8 (2025).

19. Chen, Y. et al. Discovery and engineering of avian R2 retrotransposons for all-RNA-mediated targeted DNA integration in human cells. Nat Biotechnol https://doi.org/10.1038/s41587-026-03315-w (2026) doi:10.1038/s41587-026-03315-w.

20. Muchenje, K. T. et al. Optimized R2 retroelement complexes for DNA insertion into plant genomes. Nat Biotechnol https://doi.org/10.1038/s41587-026-03197-y (2026) doi:10.1038/s41587-026-03197-y.

21. Ali, Z., Butt, H., Alghamdi, R., Moreno Ramirez, J. L. & Mahfouz, M. Efficient site-specific gene addition using R2 retrotransposons in tobacco and rice. Nat Biotechnol https://doi.org/10.1038/s41587-026-03181-6 (2026) doi:10.1038/s41587-026-03181-6.

22. Wilkinson, M. E., Frangieh, C. J., Macrae, R. K. & Zhang, F. Structure of the R2 non-LTR retrotransposon initiating target-primed reverse transcription. Science eadg7883 (2023) doi:10.1126/science.adg7883.

23. Deng, P. et al. Structural RNA components supervise the sequential DNA cleavage in R2 retrotransposon. Cell 186, 2865–2879.e20 (2023).

24. Thawani, A. et al. Structures of vertebrate R2 retrotransposon complexes during target-primed reverse transcription and after second-strand nicking. Sci Adv 11, eadu5533 (2025).

25. Yang, J. & Eickbush, T. H. RNA-induced changes in the activity of the endonuclease encoded by the R2 retrotransposable element. Mol Cell Biol 18, 3455–3465 (1998).

26. Christensen, S. M., Ye, J. & Eickbush, T. H. RNA from the 5’ end of the R2 retrotransposon controls R2 protein binding to and cleavage of its DNA target site. Proc Natl Acad Sci U S A 103, 17602–17607 (2006).

27. Aderounmu, A. M., Horton, C. A., Van Treeck, B., Rodríguez-Vargas, A. & Collins, K. DNA-bound avian R2 non-LTR retrotransposon protein recruits a second R2 protein for genome-protective second-strand nicking. Proc Natl Acad Sci U S A 123, e2619612123 (2026).

28. Kojima, K. K. Different integration site structures between L1 protein-mediated retrotransposition in cis and retrotransposition in trans. Mob DNA 1, 17 (2010).

29. McIntyre, J. J. R., Horton, C. A. & Collins, K. Different DNA repair pathways support intact or truncated insertions by R2 retrotransposon protein. Science 391, eadz3121 (2026).

30. Wah, D. A., Hirsch, J. A., Dorner, L. F., Schildkraut, I. & Aggarwal, A. K. Structure of the multimodular endonuclease FokI bound to DNA. Nature 388, 97–100 (1997).

31. Wah, D. A., Bitinaite, J., Schildkraut, I. & Aggarwal, A. K. Structure of FokI has implications for DNA cleavage. Proc Natl Acad Sci U S A 95, 10564–10569 (1998).

32. Ghanim, G. E., Hu, H., Boulanger, J. & Nguyen, T. H. D. Structural mechanism of LINE-1 target-primed reverse transcription. Science eads8412 (2025) doi:10.1126/science.ads8412.

33. Thawani, A., Ariza, A. J. F., Nogales, E. & Collins, K. Template and target-site recognition by human LINE-1 in retrotransposition. Nature 626, 186–193 (2024).

34. Jin, W. et al. Mechanism of DNA targeting by human LINE-1. Science 390, eadu3433 (2025).

35. Li, D. et al. In vivo Gene Writing with engineered retrotransposons. Cell S0092-8674(26)01201–8 (2026) doi:10.1016/j.cell.2026.09.054.

36. Anzalone, A. V., Koblan, L. W. & Liu, D. R. Genome editing with CRISPR-Cas nucleases, base editors, transposases and prime editors. Nat Biotechnol 38, 824–844 (2020).

37. Anzalone, A. V. et al. Programmable deletion, replacement, integration and inversion of large DNA sequences with twin prime editing. Nat Biotechnol 40, 731–740 (2022).

38. Patel, A., Toso, D., Litvak, A. & Nogales, E. Efficient Graphene Oxide Coating Improves Cryo-EM Sample Preparation and Data Collection from Tilted Grids. http://biorxiv.org/lookup/doi/10.1101/2021.03.08.434344 (2021) doi:10.1101/2021.03.08.434344.

39. Zheng, S. Q. et al. MotionCor2: anisotropic correction of beam-induced motion for improved cryo-electron microscopy. Nat Methods 14, 331–332 (2017).

40. Kimanius, D. et al. Data-driven regularization lowers the size barrier of cryo-EM structure determination. Nat Methods 21, 1216–1221 (2024).

41. Zivanov, J. et al. New tools for automated high-resolution cryo-EM structure determination in RELION-3. Elife 7, e42166 (2018).

42. Rohou, A. & Grigorieff, N. CTFFIND4: Fast and accurate defocus estimation from electron micrographs. J Struct Biol 192, 216–221 (2015).

43. Punjani, A., Rubinstein, J. L., Fleet, D. J. & Brubaker, M. A. cryoSPARC: algorithms for rapid unsupervised cryo-EM structure determination. Nat. Methods 14, 290–296 (2017).

44. Sanchez-Garcia, R. et al. DeepEMhancer: a deep learning solution for cryo-EM volume post-processing. Commun Biol 4, 874 (2021).

45. Pettersen, E. F. et al. UCSF ChimeraX: Structure visualization for researchers, educators, and developers. Protein Sci 30, 70–82 (2021).

46. Emsley, P., Lohkamp, B., Scott, W. G. & Cowtan, K. Features and development of Coot. Acta Crystallogr D Biol Crystallogr 66, 486–501 (2010).

47. Adams, P. D. et al. PHENIX: a comprehensive Python-based system for macromolecular structure solution. Acta Crystallogr D Biol Crystallogr 66, 213–221 (2010).

